# Time of day may not matter for immunotherapy administration

**DOI:** 10.64898/2026.12.17.775047

**Authors:** Adam M Rochussen

## Abstract

Retrospective analyses of immune checkpoint inhibition (ICI) trials have found that cancer patients who happened to be dosed in the morning fared substantially better than those dosed in the afternoon or evening. This correlation may be due to a causal effect relating to human circadian immunology or it may be due to confounding variables. After the recent retraction of the only prospective randomised control trial (RCT), the best causal evidence for the chrono-immunotherapy phenomenon comes from a handful of preclinical mouse studies. Here, I show that the large effect sizes seen in the human observational studies is exaggerated by publication bias and the causally-informative preclinical studies do not agree on a consistent biological effect of time-of-day for ICI administration. I then test the chrono-immunotherapy effect in a preregistered and blinded replication experiment involving administering anti-PD-1 at different times of day to mice bearing B16 melanoma tumours. I find zero effect of ICI dose timing using both the original study’s analysis methods and more powerful approaches. Taken together, these findings suggest that the importance of time of day for ICI administration may be overstated.

## Introduction

Diurnal rhythmicity within the human immune system has been apparent for at least 80 years [1]. In recent decades, the notion of leveraging our circadian immunology therapeutically has gained traction — primarily via dosing immunomodulatory drugs at differing times of day to optimise outcomes.

For example, several human studies purport to show a benefit of vaccination against infectious diseases given in the morning versus the afternoon or evening [2]. Mouse studies have corroborated this, with various mechanisms used to explain how vaccination at differing times of day durably alters the ensuing adaptive immune responses [3–6]. However, not all of the mouse findings are consistent with one another and the human studies are heterogeneous. A recent meta-analysis of 23 human studies found that the most common time-of-day vaccination study outcome was a null effect [7]. Further, a within-person analysis of over 5 million subjects receiving influenza vaccinations across multiple flu seasons found no benefit of morning dosing over afternoon dosing [8]. Overall, despite supportive mouse data, there seems to be no robust benefit for morning vaccination in humans.

More recently, the same idea has been applied to the timing of immune checkpoint inhibition (ICI) to treat various cancers — so-called “chrono-immunotherapy”. As for time-of-day for vaccination, a handful of causally informative mouse studies and causally uninformative retrospective analyses of human trials have produced the consensus that ICI is most effective when dosed at the beginning of the active phase (Figure 1a) [9–11].

**Figure 1.**
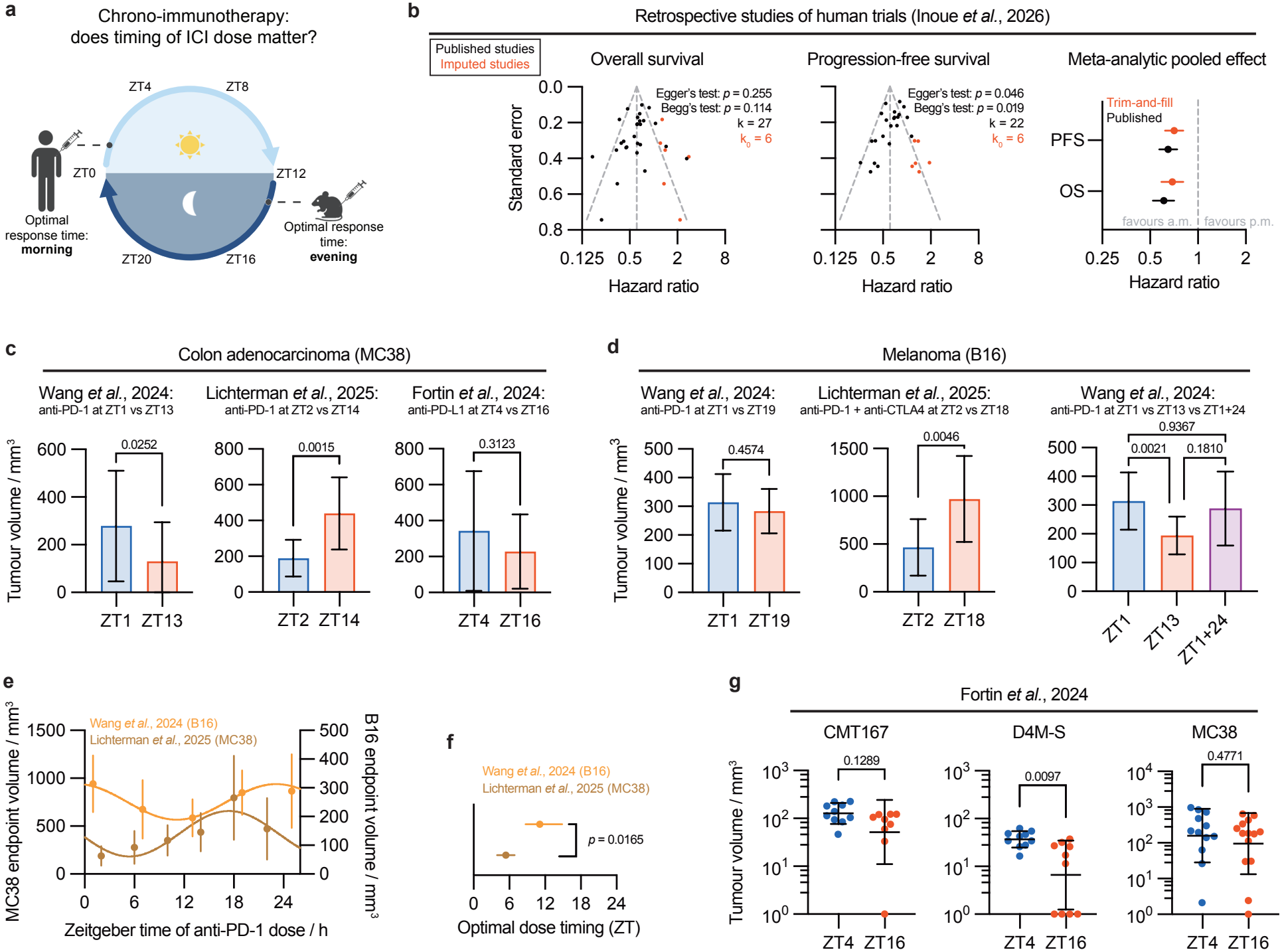
Inconsistencies in published chrono-immunotherapy data. **a**, Schematic depicting the prevailing conclusion regarding optimal time-of-day for immune checkpoint inhibitor dosing. Made with biorender.com. **b**, Publication bias in retrospective studies of human chrono-immunotherapy trials. Data adapted from Inoue *et al*., 2026 [13]. Funnel plots depict published studies in black and trim-and-fill imputations in red. Right: published and trim-and-fill-adjusted HRs with 95% CIs. **c-d**, Replotting of tumour endpoint volume data for subcutaneous MC38 (c) and subcutaneous B16 (d) tumour models from published preclinical studies [16–18]. Bars charts and error bars represent means and standard deviations. Conditions are compared via Welch’s *t* test or Dunnett’s T3 multiple comparisons test. **e**, Cosinor fit of tumour endpoint data in mice dosed at different times of day, adapted from published studies. Points and bars represent means and standard deviations. **f**, Comparison of optimal dose timing between two published studies, per cosinor analysis. Points and bars represent means and 95% CIs. Study optima were compared via extra-sum-of-squares *F* test of the fitted acrophase parameter. **g**, Log-transformed tumour endpoint data for three tumour models from Fortin *et al*., 2024 [17]. Geometric means and standard deviations shown. Conditions compared via Welch’s *t* test on log-transformed data.

Notably, there are many possible confounders for this effect that are difficult to adjust for post-hoc. For example, healthier patients may be more likely to attend early-in-day clinical appointments than sicker patients. Further, if the effect is causal and not merely a spurious correlation, the mechanism could relate to the circadian immunology of the patients — as has been suggested — or it could relate to a more mundane diurnal pattern such as heightened alertness and diligence of medical practitioners treating patients in the morning versus the evening. To be able to properly interrogate the chrono-immunotherapy effect, causally informative study design is necessary. Unfortunately, the only such study, a prospective randomised control trial published in early 2026, was swiftly retracted following serious trial registration inconsistencies and data abnormalities which implied that the study may have in fact been a retrospective analysis and not a well-controlled randomised trial [12]. Here, I try to pin down the chrono-immunotherapy effect by reanalysing published data and replicating an important preclinical experiment testing the effect of time-of-day for anti-PD-1 administration in a mouse melanoma model.

## Results

In a recent meta-analysis of retrospective studies, morning administration of ICI was found to correlate with substantially better overall survival (OS) and progression-free survival (PFS) than administration later in the day across all cancer types [13]. The magnitude of the chrono-immunotherapy is enormous — almost a doubling in median PFS and OS for morning dosing over afternoon/evening dosing. However, the authors reported potential publication bias for PFS. I replicated this finding (Figure 1b). In addition to significant small-study effects for PFS (Egger’s test *p* = 0.046, Begg’s test *p* = 0.019), there is clear visual asymmetry in funnel plots for both OS and PFS (Figure 1b). To determine the impact of these small-study effects, for which publication bias is one possible explanation, I performed “trim and fill” imputation [14]. This method conservatively adjusts for bias, since not all bias is detectable meta-analytically. Trim-and-fill imputation reduced the magnitude of the effect size, but did not eliminate the significant benefit observed for patients dosed in the morning: hazard ratio point estimates were adjusted upwards from 0.61 to 0.69 for OS and from 0.65 to 0.71 for PFS (Figure 1b). Thus, the observational finding that early-in-day doses of ICIs correlate with better outcomes seems to be slightly exaggerated by small-study effects, but is nonetheless a robust finding.

After the recent retraction of the only prospective chrono-immunotherapy RCT [15], the only remaining causal evidence comes from preclinical mouse studies. In 2024, Wang *et al*. first demonstrated this effect in mouse subcutaneous melanoma (B16) and colon adenocarcinoma (MC38) models treated with anti-PD-1 [16]. They proposed that circadian expression of PD-1 on T cells and ICAM-1 on endothelial cells drove the effect. A week later, Fortin *et al*. showed that dosing anti-PD-L1 at different zeitgeber times (ZTs) could impact tumour growth for subcutaneous MC38, lung carcinoma (CMT167), and melanoma (D4M-S), arguing that circadian fluctuations in myeloid-derived suppressor cell abundance drove the effect [17]. In 2025, Lichterman and colleagues published a preprint where they also found time-of-day-of-administration effects for ICIs treating subcutaneous B16 and MC38 tumours [18]. Their proposed mechanism pointed to rhythmic expression of *Cx3cl1* by dendritic cells, which created rhythmic tumour infiltration of CD8^+^ T cells. Each of these three studies used slightly different methodologies, including different dosing timings, ICI regimens, and different tumour inoculation procedures. Further, mouse facilities differ in many known and unknown ways. Nonetheless, similar experiments were performed in all three studies that would be expected to produce similar findings if the underlying biological effect were robust.

To dissect and compare these findings, I performed manual plot digitisation of tumour endpoint data from these studies and reanalysed the results. In the subcutaneous MC38 model, the results across the three studies conflict, with one finding a significant benefit from dosing at the start of the active phase, another finding a significant effect from dosing at the start of the inactive phase, and the third finding a null result (Figure 1c).

For the B16 model, Lichterman *et al*. found a strong benefit when dosing at ZT2 compared to ZT18, but similarly timed doses produced a null result in Wang *et al*. (Figure 1d). Meanwhile, Wang *et al*. found worst tumour control from ICI dosed at ZT1, while dosing just one hour later, at ZT2, produced the best outcomes in Lichterman *et al*. (Figure 1d).

Both Lichterman *et al*. and Wang *et al*. performed around-the-clock dosing (for MC38 and B16 models respectively), which allowed for rhythmic analysis of the endpoint tumour sizes for mice dosed at even intervals across the 24 h period (Figure 1e). While both papers report significant rhythmicity, the phases of these rhythms do not align. I found the fitted optimal dose timings were significantly different (*p* = 0.0165) — at ZT11.2 for Wang *et al*. and ZT5.4 for Lichterman *et al*. (Figure 1f). In humans, these optima would correspond to around 6 a.m. and midnight respectively, if we assume a 7 a.m. habitual wakeup time. Interestingly, this does not map well onto the retrospectively analysed human data, where we see strongly beneficial outcomes from doses given in the mid-morning compared to doses given in the late afternoon. No mouse data have shown a significant difference between doses given a mere six hours apart, though this appears to be the case in the observational human data.

Finally, even within the same study, the chrono-immunotherapeutic effect is not robust. Reanalysing data from Fortin *et al*., I found a significant benefit of dosing at ZT16 versus ZT4 only for the D4M-S melanoma model (driven by several zero values), and not for either of their other two models (the CMT167 alveolar lung carcinoma line, and MC38 colon adenocarcinoma line) (Figure 1g).

To add clarity to the current picture, I performed a replication of a key chrono-immunotherapy experiment, using the subcutaneous B16 melanoma model and treating mice with anti-PD-1 at ZT1, ZT13, or ZT1 the following day to be able to distinguish between rhythmicity and a longitudinal trend. Copying the methods of Wang *et al*. as closely as possible, I preregistered my protocol and analysis plan (Figure 2a). Crucially, after treating all mice, a colleague re-labelled and shuffled mouse cages such that I was blinded to treatment group for tumour measurements. Analysing the tumour growth data in the same way as Wang *et al*., I found no significant effect from ICI dose timing in aggregate (repeated measures two-way ANOVA treatment effect: *p* = 0.5887), or via pairwise comparison at endpoint (Tukey’s multiple comparisons test, ZT1 vs ZT13: *p* = 0.4363) (Figure 2b, c).

**Figure 2.**
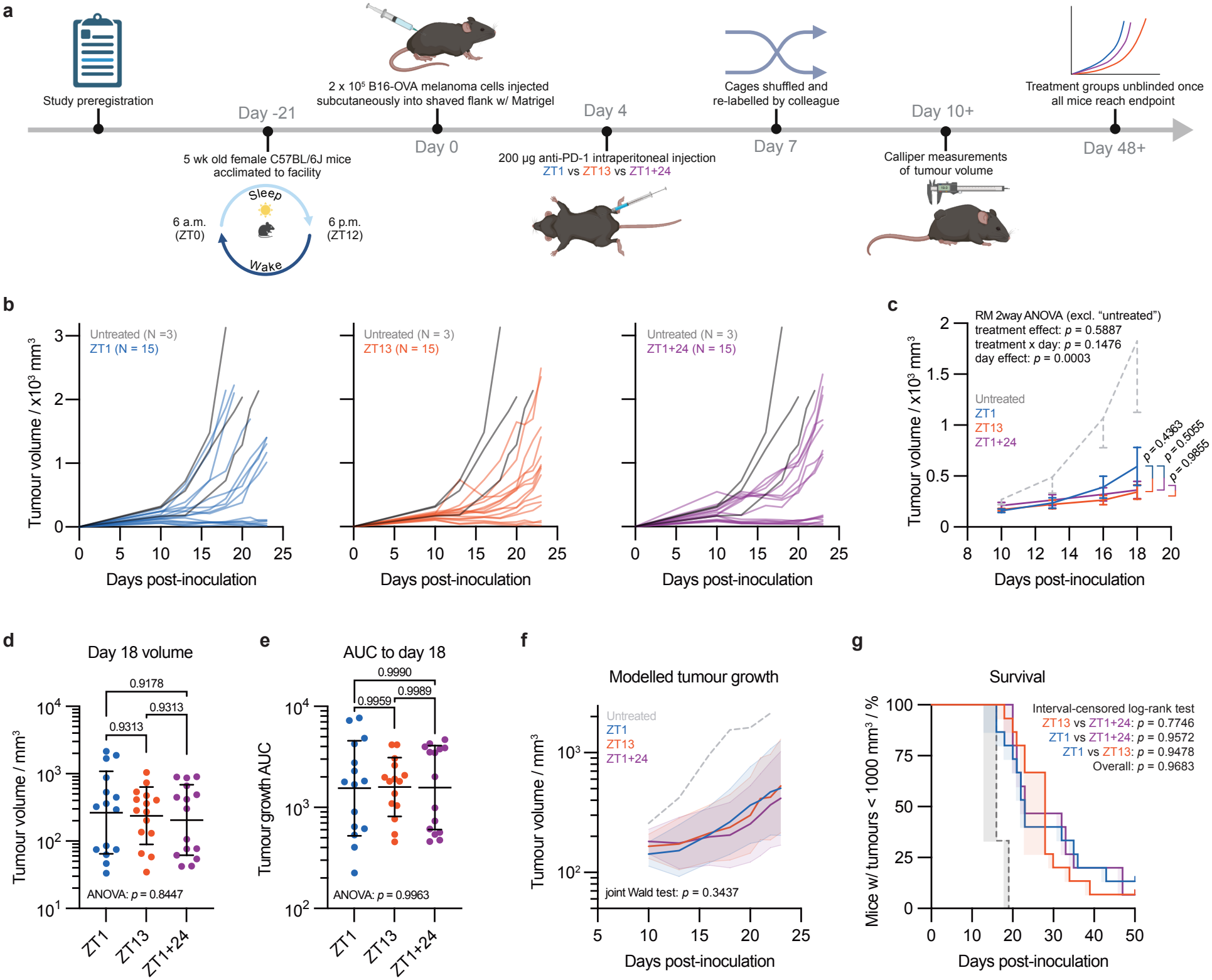
Chrono-immunotherapy mouse experiment replication. **a**, Experimental outline. Made with biorender.com. **b**, Spider plots for tumour growth in individual mice. Each treatment group shown separately (N = 15 each), with untreated arm (N = 3) repeated in each plot. **c**, Linear scale tumour growth over time until first mouse euthanisation event (day 18). Treatment groups were compared via repeated measures two-way ANOVA with Tukey’s multiple comparisons test at endpoint. Means and standard error of the mean shown. **d-e**, Log-scale endpoint tumour volumes (d) and growth curve trapezoidal area-under-the-curve up to final day with all mice alive (e). Geometric means and standard deviations shown. Log-transformed data were compared via one-way ANOVA and Holm-Šídák multiple comparisons test. **f**, Modelled tumour growth (via mixed model for repeated measures; see Methods). Lines and shaded areas represent estimated marginal means and 95% confidence intervals. Dotted grey line is the geometric mean for the untreated mice. **g**, Interval-censored survival analysis, using 1000 mm^3^ as the euthanisation endpoint. Lines represent right-censored Kaplan-Meier plots, with shaded areas representing the event uncertainty interval.

Preclinical studies commonly assume normally distributed tumour growth data (e.g., using ANOVA and *t* tests on untransformed data), but tumour growth is typically logarithmic. Assuming a normal distribution for lognormally distributed data can produce spurious results, including biasing towards the null hypothesis or generating false positive results from outliers on the linear scale that are not outliers on the logarithmic scale. To prevent this, I compared endpoint tumour size and growth curve area-under-the-curve (AUC) after log-transformation and, again, found no effect (endpoint ANOVA *p* = 0.8447; AUC ANOVA *p* = 0.9963) (Figure 2d, e). To increase statistical power, I used the mixed models for repeated measures (MMRM) framework to model tumour growth — as prespecified. Again, I found zero difference between growth curves (joint Wald test treatment main effect: *p* = 0.3437) and the estimated marginal means for each treatment group exhibited marked similarity (Figure 2f). Finally, using an interval-censored method to avoid bias to the null from right-censored data that is common among preclinical survival analyses, I found no difference in survival between groups (*p* = 0.9683) (Figure 2g).

Overall, these data suggest that time-of-day of ICI administration has no effect on tumour growth in the subcutaneous B16 melanoma mouse model.

## Discussion

Two key differences between my replication and the pre-existing mouse studies are that I preregistered my study and blinded myself to treatment groups prior to data collection. Pre-registration is essential to guard against *p*-hacking, whereby a range of statistical analyses are iteratively tested until a significant result is achieved, and also *N*-hacking, whereby preclinical studies are performed in successive waves of mouse cohorts until a significant result is achieved [19]. Meanwhile, blinding is the best way to prevent subconscious bias from affecting results. This is especially important for manual calliper-based tumour measurements, where human bias and error can sway results — especially when tumours are small (*<*500 mm^3^).

For chrono-immunotherapy studies, technical error may be another potential source of bias. Intra-peritoneal injection of immunotherapeutic antibodies requires precision and dexterity may suffer if the experimenter is fatigued from around-the-clock dosing. Accurate syringe loading is also challenging in the dark under red light. The fact that Wang *et al*. found similar tumour growth between untreated mice and mice treated with anti-PD-1 at ZT1 is surprising and might be explained by unsuccessful intra-peritoneal injections at this time point. Of course, biological stochasticity and differences in mouse facilities may also contribute to null or positive findings.

It is possible that my data here are falsely negative, and future studies will be required to reach consensus either way. Such studies should aim to employ preregistration, blinding, and appropriate tumour growth analysis methods like MMRM and log-transformed endpoint comparisons. Ultimately, only prospective human RCTs will provide clinically informative data. In light of the inconsistencies in published data and null results reported here, immuno-oncologists and circadian immunologists should moderate expectations regarding the importance of time of day of ICI administration.

## Methods

### Reanalysis of published data

Data are reanalysed and replotted here in accordance with copyright licenses of the relevant journals. All statistical tests are two-tailed.

#### Publication bias adjustment

For reanalysis of Inoue *et al*. (2026), hazard ratios (HRs) and confidence intervals (CIs) were extracted from Figures 2 and 3 [13]. To replicate funnel plots, standard errors were calculated from confidence interval limits as

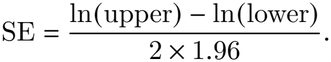

SE values were then plotted against HRs on a logarithmic scale in GraphPad Prism software (Version 11.2.0). Egger’s and Begg’s tests for small-study effects were performed in Python. For bias adjustment, trim-and-fill imputation was performed in Python [14]. Symmetry-restoring imputed points were plotted in red on top of the published studies in black for funnel plots. For both PFS and OS, six non-existent studies were imputed (k_0_ = 6). Random-effects HRs with 95% CIs were adjusted via trim-and-fill from 0.61 (0.53-0.71) to 0.69 (0.59-0.81) for OS and from 0.65 (0.57-0.74) to 0.71 (0.62-0.81) for PFS. Data and code for this analysis can be found here: https://doi.org/10.5281/zenodo.25363789

#### Preclinical study data extraction and reanalysis

For reanalysis of preclinical studies, mean and standard error values (or individual data points where available) were manually extracted from published figures using Plot Digitizer (https://plotdigitizer.com/app). Extracted data are available as Supplementary Data. Relevant published figures were Figure 5a, 5b, and S6c from Wang *et al*. (2024) [16], Figure 5k, 5l, and 5m from Fortin *et al*. (2024) [17], and Figure 1b and 1i from Lichterman *et al*. (2025) [18]. Data were replotted and statistical tests performed in GraphPad Prism software (version 11.2.0). Standard deviations were calculated by using extracted SEM values and n values from published figure captions 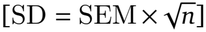. Bar charts with standard deviations were plotted on linear axes when individual data points were unavailable. Data points and mean ± SD were plotted on log-scale when individual points were available. For log-transformation of tumour volumes, zero values were converted to 1. Welch’s *t* test was used for comparisons of two treatment times. One-way ANOVA and Holm-Šídák multiple comparisons tests were used for comparisons of three treatment times. For cosinor analysis, endpoint tumour volumes for mice treated at different times around the clock fitted to the model

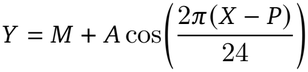

in GraphPad Prism software (v. 11.2.0), where *M* is the mesor, *A* is the amplitude, and *P* is the acrophase. Acrophase values (i.e., worst dosing times) were statistically compared between the two studies by mean-norming the data for each study prior to fitting, and then performing extra sum-of-squares *F* test to test for differing acrophase values. Optimal dosing timing was then plotted as the fitted acrophase values for each curve ± 95% CIs translated by 12 hours. This method is functionally equivalent to CircaCompare [20].

### B16 melanoma model anti-PD-1 chrono-immunotherapy replication

Experimental procedure, sample size calculation, and statistical analysis plan were all preregistered: https://doi.org/10.17605/OSF.IO/NHMDQ. Data and code are available at: https://doi.org/10.5281/zenodo.25363789

#### Mice

All mouse experiments were reviewed and approved by the Institutional Animal Care and Use Committee of the Salk Institute for Biological Studies (IACUC Protocol #12-00026). Female C57BL/6J mice aged 5 weeks were purchased from The Jackson Laboratory (Strain # 000664) and acclimated to the mouse facility for three weeks. Mice were housed five per cage (or three per cage for untreated mice) with ad libitum access to water and Laboratory Rodent Diet (LabDiet, #5001). All cages used corn cob bedding and cardboard nesting material and were replaced every 10-14 days with freshly autoclaved cages. Mice were housed under 12:12 lighting conditions in controlled environment with temperature between 20.5 and 21.0 °C and humidity between 63% and 70%. Lights went on at 6 a.m. (ZT0) and off at 6 p.m. (ZT12).

#### Cells

B16-OVA (ATCC, CRL-3686) melanoma cells were maintained in a HeraCell 240i incubator set to 37 °C and 5% CO2 with a humidified atmosphere using DMEM (ThermoFisher/Gibco, #11965092) supplemented with 10% foetal bovine serum (GemCell #100-500), 1X GlutaMAX™ (ThermoFisher/Gibco, #35050061), 1 mM sodium pyruvate (ThermoFisher/Gibco, #11360070), and 100 U/mL penicillin-streptomycin (ThermoFisher/Gibco, #15140122). Cells were routinely tested for mycoplasma and used after fewer than 10 passages.

#### Tumour inoculation

Mice were inoculated with tumours at age 8 weeks. One day prior to inoculation, the right flanks of mice were shaved. The following day, B16-OVA cells were trypsinised, quenched with serum-containing medium, and washed via centrifugation and resuspension in cold HBSS (ThermoFisher/Gibco, #14025092). Cells were then resuspended at a concentration of 5 × 10^6^ / mL in cold HBSS. Using pre-chilled tips, syringes, and needles, 50 μL of cell suspension was mixed with 50 μL of ice-cold growth factor reduced, LDEV-free, phenol red-free Matrigel matrix (Corning, #6000025301) in a 1.5 mL tube on ice and the resulting 100 μL mix was injected subcutaneously into the shaven right flank of an anaesthetised mouse with a 25 G needle.

#### Immunotherapy

At 7 a.m. and 7 p.m. on day 4 post-inoculation and 7 a.m. on day 5 post-inoculation, 15 mice (three cages of five) were treated with 200 μg of anti-PD-1 (BioXCell, #BP0273, clone 29F.1A12™) via intra-peritoneal injection. For the 7 p.m. injections, work was performed in the dark using a red-light headlamp. A cage of three mice was left untreated to provide a benchmark for tumour growth. Card labels with the treatment group information were added to each cage.

#### Tumour measurements

On day 7 post-inoculation, a colleague replaced treatment group-identifying cards with randomly numbered cards instead and shuffled the positions of the cages such that subsequent measurements would be blind to treatment group. From day 10 post-inoculation onwards, tumours were measured with digital callipers (LouisWare) along their longest axis (length) and the axis perpendicular to length (width). Volume was computed as length × width × width × 0.5. Tumours were initially measured every 2-3 days, and then daily. Humane endpoints that warranted euthanisation included length *>* 20 mm, volume *>* 2000 mm^3^, and tumour laceration. To allow for experimental continuation after a logistical hiatus between day 23 and day 28 post-inoculation, endpoint for survival analysis was altered to 1000 mm^3^ part way through data collection. The experimenter was unblinded to the treatment groups only after all data were collected and all mice euthanised.

#### Tumour growth analysis

All statistical analysis excluded the untreated mouse group. This control group was expressly for the purpose of verifying that treatment was successful. Three treatment times 12 hours apart were included to confirm a rhythmic effect (i.e., ZT1 and ZT1+24 would be similar, with ZT13 being different), rather than a simple longitudinal trend.

To mimic the analysis of Wang *et al*. (2024) [16], untransformed tumour growth data up until the first mouse euthanisation event (day 18) were analysed via repeated measures two-way ANOVA in GraphPad Prism (version 11.2.0). Day 18 endpoints were additionally compared via Tukey’s multiple comparisons test. Since tumour growth data is logarithmic, endpoint volumes were also log-transformed and compared via one-way ANOVA and Holm-Šídák multiple comparisons test. Trapezoidal AUC from day 10 to day 18 were also calculated and compared in the same way. No evidence for a longitudinal trend from ZT1 to ZT13 to ZT1+24 was found (Spearman’s *ρ* = −0.0503, *p* = 0.7428).

To increase statistical power with the same data, linear modelling was performed. A mixed-model repeated-measures (MMRM) analysis was fitted using the “mmrm” and “emmeans” packages in R software, using log-transformed tumour volume data up to day 23 post-inoculation, as pre-specified. Treatment arm, day (treated as a categorical factor), and their interaction were treated as fixed effects. Within-mouse correlation was modelled by a covariance matrix chosen by lowest Akaike information criterion (AIC) from the following list of identifiable structures: compound symmetry (AIC = 653.89), first-order autoregressive (AR1) (AIC = 403.63), heterogeneous AR1 (with day-specific variances) (AIC = 307.46), and unstructured (AIC = 226.57). Fixed effects were compared via joint Wald statistics converted to an F-test using the Kenward-Roger degrees of freedom approximation (necessary for smaller sample sizes). Neither the main treatment effect (*F*_2,42_ = 1.096, *p* = 0.3437) nor the treatment x day interaction (*F*_14,51.2_ = 1.703, *p* = 0.0840) was significant.

### Mouse survival analysis

For survival analysis, 1000 mm^3^ was used as endpoint. To reduce the null-bias created by gaps in daily measurements, an interval-censored analysis was used via the “interval” R package. Conditions were compared statistically with interval-censored log-rank tests based on the non-parametric maximum likelihood estimator of the survival function [21]. Raw *p*-values for pairwise comparisons are shown in Figure 2g (Holm-adjusted *p*-values for all three comparisons are 1.0). For visualisation, normal (i.e., right-censored) and left-censored (i.e., the penultimate measurement day) Kaplan-Meier plots were produced and the area in-between shaded as the event uncertainty interval.

## Declarations

## Acknowledgements

The author wishes to thank staff at the Salk Institute Animal Resources Department for mouse husbandry services and Dr Suraj Pathak for assistance with blinding.

## Ethics

All mouse procedures were reviewed and approved by the Institutional Animal Care and Use Committee of the Salk Institute for Biological Studies (IACUC Protocol #12-00026).

## Data availability

Extracted data from published preclinical studies are available as Supplementary Data. Other raw data and code are available at: https://doi.org/10.5281/zenodo.25363789

## Contributions

Conceptualization, data curation, formal analysis, investigation, methodology, project administration, resources, software, validation, visualization, writing – original draft, writing – review & editing; AMR.

## References

[1] Elmadjian F, Pincus G. A study of the diurnal variations in circulating lymphocytes in normal and psychotic subjects. J Clin Endocrinol Metab [Internet]. Oxford Academic; 1946 [cited 2025 Feb 25];6:287–94. 10.1210/JCEM-6-4-287

[2] Vink K, Kusters J, Wallinga J. Chrono-optimizing vaccine administration: a systematic review and meta-analysis. Front Public Health [Internet]. Frontiers Media SA; 2025 [cited 2026 Nov 14];13:1516523. 10.3389/FPUBH.2025.1516523/FULL

[3] Cervantes-Silva MP, Carroll RG, Wilk MM, Moreira D, Payet CA, O’Siorain JR, et al. The circadian clock influences T cell responses to vaccination by regulating dendritic cell antigen processing. Nature Communications 2022 13:1 [Internet]. Nature Publishing Group; 2022 [cited 2026 Nov 14];13:7217-. 10.1038/s41467-022-34897-z

[4] Weng X, Ouyang Q, Wang H. Dynamic mechanisms of time-of-day-dependent adaptive immunity and vaccination responses. Biophys J [Internet]. Cell Press; 2026 [cited 2026 Nov 14];125:5160–74. 10.1016/J.BPJ.2026.01.041

[5] Nobis CC, Laramée GD, Kervezee L, de Sousa DM, Labrecque N, Cermakian N. The circadian clock of CD8 T cells modulates their early response to vaccination and the rhythmicity of related signaling pathways. Proc Natl Acad Sci U S A. National Academy of Sciences; 2019;116:20077–86. 10.1073/pnas.1905080116

[6] Druzd D, Matveeva O, Ince L, Harrison U, He W, Schmal C, et al. Lymphocyte Circadian Clocks Control Lymph Node Trafficking and Adaptive Immune Responses. Immunity [Internet]. Cell Press; 2017 [cited 2025 Feb 6];46:120–32. 10.1016/j.immuni.2016.12.011

[7] Wyse CA, Rudderham LM, Nordon EA, Ince LM, Coogan AN, Lopez LM. Circadian Variation in the Response to Vaccination: A Systematic Review and Evidence Appraisal. J Biol Rhythms [Internet]. SAGE Publications Inc.; 2024 [cited 2026 Nov 14];39:219. 10.1177/07487304241232447

[8] Wong KK, Jena AB. Time of Day of Influenza Vaccination and Subsequent Influenza Risk. JAMA Netw Open [Internet]. American Medical Association; 2026 [cited 2026 Nov 14];9:e2625267–e2625267. 10.1001/JAMANETWORKOPEN.2026.25267

[9] Pick R, Wang C, Zeng Q, Gül ZM, Scheiermann C. Circadian Rhythms in Anticancer Immunity: Mechanisms and Treatment Opportunities. Annu Rev Immunol [Internet]. Annual Reviews; 2024 [cited 2025 Mar 10];42:83–102. 10.1146/ANNUREV-IMMUNOL-090122-050842/CITE/REFWORKS

[10] Karaboué A, Innominato PF, Wreglesworth NI, Duchemann B, Adam R, Lévi FA. Why does circadian timing of administration matter for immune checkpoint inhibitors’ efficacy? British Journal of Cancer 2024 131:5 [Internet]. Nature Publishing Group; 2024 [cited 2025 May 11];131:783–96. 10.1038/s41416-024-02704-9

[11] Li L, Zhang C, Zhang T. Synchronizing immunity with time: unlocking the potential of chrono-immunotherapy in cancer. Front Immunol. Frontiers Media SA; 2026;17:1887336. 10.3389/FIMMU.2026.1887336/FULL

[12] Huang Z, Zeng L, Ruan Z, Zeng Q, Yan H, Jiang W, et al. Retraction note: Time-of-day immunochemotherapy in non-small cell lung cancer: a randomized phase 3 trial (Nature Medicine, (2026), 32, 4, (1233-1240), 10.1038/s41591-025-04181-w). Nat Med [Internet]. Nature Research; 2026 [cited 2026 Nov 15];32:2691. 10.1038/S41591-026-04508-1;SUBJMETA

[13] Inoue S, Tsuboi I, Miszczyk M, Miyajima K, Roessler N, Alfarhan AR, et al. Time-of-Day Immunotherapy Administration and Outcomes in Advanced Cancers: A Systematic Review and Meta-Analysis. JAMA Netw Open [Internet]. American Medical Association; 2026 [cited 2026 Nov 15];9:e2610815–e2610815. 10.1001/JAMANETWORKOPEN.2026.10815

[14] Duval S, Tweedie R. Trim and Fill: A Simple Funnel-Plot–Based Method of Testing and Adjusting for Publication Bias in Meta-Analysis. Biometrics [Internet]. Oxford Academic; 2000 [cited 2026 Nov 15];56:455–63. 10.1111/J.0006-341X.2000.00455.X

[15] Huang Z, Zeng L, Ruan Z, Zeng Q, Yan H, Jiang W, et al. RETRACTED ARTICLE: Time-of-day immunochemotherapy in non-small cell lung cancer: a randomized phase 3 trial. Nature Medicine 2026 32:4 [Internet]. Nature Publishing Group; 2026 [cited 2026 Nov 15];32:1233–40. 10.1038/s41591-025-04181-w

[16] Wang C, Zeng Q, Gül ZM, Wang S, Pick R, Cheng P, et al. Circadian tumor infiltration and function of CD8+ T cells dictate immunotherapy efficacy. Cell [Internet]. Elsevier; 2024 [cited 2024 May 13];11:2690–2702.e17. 10.1016/J.CELL.2024.04.015

[17] Fortin BM, Pfeiffer SM, Insua-Rodríguez J, Alshetaiwi H, Moshensky A, Song WA, et al. Circadian control of tumor immunosuppression affects efficacy of immune checkpoint blockade. Nat Immunol [Internet]. Nature Research; 2024 [cited 2025 May 11];25:1257–69. 10.1038/s41590-024-01859-0

[18] Lichterman JN, Srinivasan T, Wang R, Dende C, Zarek C, Ramirez JI, et al. Timing of immune checkpoint blockade shapes anti-tumor immunity via a clock-dependent chemokine axis. bioRxiv [Internet]. Cold Spring Harbor Laboratory; 2025 [cited 2026 Nov 15];2025.11.03.686293. 10.1101/2025.11.03.686293

[19] Reinagel P. Is N-Hacking Ever OK? The consequences of collecting more data in pursuit of statistical significance. PLoS Biol [Internet]. Public Library of Science; 2023 [cited 2026 Nov 15];21:e3002345. 10.1371/JOURNAL.PBIO.3002345

[20] Parsons R, Parsons R, Garner N, Oster H, Rawashdeh O. CircaCompare: a method to estimate and statistically support differences in mesor, amplitude and phase, between circadian rhythms. Bioinformatics [Internet]. Oxford Academic; 2020 [cited 2025 Jul 15];36:1208–12. 10.1093/BIOINFORMATICS/BTZ730

[21] Fay MP, Shaw PA. Exact and Asymptotic Weighted Logrank Tests for Interval Censored Data: The interval R Package. J Stat Softw [Internet]. University of California at Los Angeles; 2010 [cited 2026 Oct 16];36:1–34. 10.18637/JSS.V036.I02

